# Hyperbaric Oxygen Therapy Protects Against Neuroinflammation-Mediated Pain Chronification in a Rat Model of Provoked Vulvodynia

**DOI:** 10.64898/2026.12.16.774482

**Authors:** Saher Abu-Ata, Tia Salem, Yaseen Awad-Igbaria, Mona Badran, Areen Abu-oxa, Reem Sakas, Yara Bishara, Eden Kravchenko-Taratine, Jacob Bornstein, Lior Lowenstein, Eilam Palzur

## Abstract

**Background:** Provoked vulvodynia (PV) is a common chronic pain condition characterized by vulvar allodynia and dyspareunia in the absence of an identifiable cause. Repeated episodes of vulvar inflammation may trigger neuroimmune responses that sensitize peripheral afferents and spinal nociceptive circuits. Emerging evidence suggests that hyperbaric oxygen therapy (HBOT) can prevent the transition to persistent pain. Its anti-inflammatory and neuroprotective properties provide a rationale for early intervention, but whether HBOT administered during the initial inflammatory phase can prevent PV remains untested.

**Methods:** Here, we tested whether early hyperbaric oxygen therapy (HBOT) could limit the transition from inflammatory to chronic vulvar pain in a rat model of provoked vulvodynia (PV). We induced recurrent vulvar inflammation with three local zymosan injections, 7 days apart. The 21-day HBOT regimen began during the inflammatory phase and continued for 7 days after the last vulvar injection. We assessed vulvar mechanical and thermal sensitivity, anxiety-like behavior, and sexual motivation. In vulvar and spinal cord tissues, we measured gene-expression by quantitative PCR (qPCR) and assessed molecular changes by immunofluorescence.

**Results:** Repeated vulvar inflammation produced persistent mechanical and thermal hypersensitivity, increased anxiety-like behavior, and reduced sexual motivation. Spinal expression of IL-6, Iba1, TRPA1, and mGluR5 also increased following repeated vulvar inflammation. Early HBOT significantly attenuated vulvar hypersensitivity and improved behavioral outcomes. These benefits were associated with lower spinal expression of markers of early neuroinflammation and mediators implicated in central sensitization.

**Conclusion:** In this rat model, chronic vulvar pain was associated with maladaptive neuroimmune and nociceptive signaling along the vulvar-spinal pathway. Persistent hypersensitivity may help explain the observed reduction in sexual motivation and anxiety-like behavior. Strikingly, early HBOT reduced spinal markers of neuroinflammation and limited the development of persistent vulvar hypersensitivity. These findings suggest that targeting neuroimmune signaling during the initial inflammatory phase may help prevent the transition to chronic vulvar pain.

## Introduction

Provoked vulvodynia (PV) a chronic pain condition affecting the vulvar region, characterized by pain elicited by light touch or pressure with no clear pathology ^1,2^. It affects a substantial proportion of women ^3–5^ and is associated with significant impairment in sexual function and quality of life^6–9^. Despite its clinical relevance, the pathophysiology of PV remains incompletely understood and is believed to result from a multifactorial interplay among genetic, hormonal, psychological, immune, and neurobiological factors^1,10–12^.

Repeated vulvovaginal inflammation has emerged as a major contributing factor in PV. Clinical studies have reported associations between recurrent vulvovaginal candidiasis or other inflammatory insults and subsequent development of PV^11–13^. Consistent with this, findings from animal models show that repeated vulvar inflammatory insults produce long-lasting vulvar hypersensitivity that persists after resolution of overt inflammation, recapitulating key features of the human condition^5,6,14–16^.

A substantial body of research implicates neuroinflammation as a key driver of peripheral and central sensitization^14,17–19^. Accordingly, these findings support the concept that recurrent peripheral inflammation induces persistent alterations in nociceptive processing that outlast the initiating inflammatory insult. Importantly, such neuroimmune mechanisms are increasingly recognized as shared drivers across diverse chronic pain conditions^20–23^ . We and others reported consistent evidence implicating neuroimmune and neuromodulatory mechanisms in the development and persistence of chronic vulvar pain following repeated inflammation^20,24,25^ . Thus, the results show that recurrent vulvar inflammation induces sustained spinal microglial activation, increased pro-inflammatory cytokines, and upregulation of nociceptive channels TRPA1 and TRPV1 in the vulvar-spine sensory pathways. Moreover, increased expression of central sensitization marker including glutamatergic receptors, N-methyl-D-aspartate (NMDA) receptor and metabotropic glutamate receptor 5 (mGluR5)^3,6,14,26,14,26^. Together, these findings suggest that repeated peripheral inflammation (vulvar) induces persistent neuroinflammatory and neuromodulatory changes that may underlie chronic vulvar pain^6,14,26,27^.

These findings lead to the hypothesis that timely regulation of neuroinflammation during the initial inflammatory phase could block the progression from acute to chronic vulvar pain^28–30^ . Hyperbaric oxygen therapy (HBOT), which involves administration of 100% oxygen under elevated atmospheric pressure is a clinically established treatment with emerging anti-inflammatory and neuroprotective properties^31–33^. Preclinical studies demonstrate that HBOT suppresses pro-inflammatory cytokine production, modulates glial activation, and attenuates nociceptive signaling, suggesting its potential to influence both immune and neuronal components of pain pathways^31–36^.

However, whether early HBOT can modulate the neuroimmune response that follows repeated vulvar inflammation and thereby limit the subsequent development of chronic vulvar pain remains unclear. In the current study, we evaluated the preventive effect of HBOT during the inflammatory phase in a rat model of PV induced by repeated vulvar inflammation. Specifically, we examined whether HBOT reduced the severity of vulvar mechanical and thermal hypersensitivity, anxiety-like behavior, and reduced sexual motivation. We also assessed whether it suppressed early inflammatory responses and attenuated longer-term changes in spinal nociceptive markers and vulvar pain channel expression.

## Materials and Methods

### Animal

Female Sprague-Dawley rats (230–280 g; 12 weeks old) were used in this study. Animals were randomly assigned to experimental groups. All animal procedures were approved by the Bar-Ilan University Animal Care Committee and carried out in accordance with the National Institutes of Health Guide for the Care and Use of Laboratory Animals. During the study, animals were housed in groups of 3-4 rats in a sterilized solid-bottom cage with contact bedding under controlled temperature and a 12:12 h light/dark cycle. Animals were maintained on a standard pellet diet, and water was supplied ad libitum.

### Study design

Three parallel experimental groups were studied (n=8 rats/group/timepoint): Zymosan (inflamed, untreated control): repeated vulvar zymosan injections, Saline (Saline injected, untreated control): repeated saline injections and Zymosan + HBOT (inflamed, HBOT treated): repeated zymosan + daily HBOT (2.0 ATA, days 1-21). Control groups: Saline vehicle controls established baseline responses; untreated zymosan controls assessed disease progression without intervention.

### Provoked vulvodynia model

A rat model of PV was produced using repeated inflammation by Zymosan, a glycan derived from a yeast cell wall^6^ (Awad-Igbaria et al., 2022a). Briefly, three injections of 300 μL Zymosan (10 μg/mL) were administered to the vulvar area, with 150 μL injected into each side of the vulva at 7-day intervals. The injection was carried out under Isoflurane anesthesia (3% isoflurane in 100% oxygen).

### HBO treatment

Hyperbaric oxygen therapy (HBOT) was performed according to our previous studies^34,37^. This protocol was chosen based on our previous preclinical studies demonstrating strong anti-inflammatory and antinociceptive effects at this pressure and exposure duration across various models. Briefly, a cylindrical HBO chamber (Hipertech Inc., Istanbul, Turkey) was used for the treatment. Rats assigned to the HBOT group were transferred to the treatment room in their home cages and allowed to habituate for 30 minutes. Prior to treatment, the chamber was flushed with 100% oxygen monitored using Servomex Oxygen Analyzer 570A (Servomex group, Egham, UK) for 10 minutes. The pressure was then gradually increased at a rate of 0.1 atmospheres absolute (ATA) per minute until reaching 2.5 ATA and was maintained for 90 minutes. Untreated groups (Saline and zymosan groups) were placed in the chamber under normobaric air (room pressure) for the same duration and schedule, serving as a sham condition to control for handling and chamber exposure. During the session, animals were continuously monitored by the experimenter.

### Behavioral tests and pain assessment

#### Mechanical sensitivity

Mechanical sensitivity was assessed using an electronic Von Frey device (Cat. No. 38450; Ugo Basile, Varese, Italy). 30 minutes prior to testing, rats were placed in individual measuring chambers (15 × 15 cm Plexiglas boxes with a metal mesh floor elevated 20 cm above the bench) for acclimatization. A punctate mechanical stimulus was applied to the vulvar area, and a positive response was defined as an immediate withdrawal of the vulva following stimulation. Five measurements were taken per animal, and the average was used for analysis.

#### Thermal sensitivity

Thermal sensitivity was assessed using a computer-controlled hot plate analgesia meter (Cat. No. 3515-022; Ugo Basile, Varese, Italy). Animals were placed individually in a Plexiglas cylinder (15.5 cm diameter, 25 cm height) with a perforated cover, positioned on the dynamic hot plate (DHP), rats were first transferred to the testing room in their home cages and allowed to habituate for one hour. And, then rats were placed on the plate at a baseline temperature of 35 °C for at least 15-minute acclimatization period. Following habituation, the plate temperature was increased at a rate of 1 °C per minute until reaching 45 °C (r² = 1). An observer blinded to the experimental conditions recorded behavioral responses, including hind paw or vulvar licking, escape behavior (jumping), and rearing, at each 1 °C interval.

### Elevated plus-maze (EPM)

The elevated plus maze apparatus consisted of two open arms (50 × 10 cm) and two closed arms (50 × 10 × 30 cm), all constructed from opaque Perspex and elevated 40 cm above the floor. At the start of each session, rats were placed in the central area of the maze, facing one of the open arms. Each session lasted 5 minutes. The duration spent and number of entries into each arms were recorded to assess anxiety-like behavior. In addition, anxiety index was calculated as described before^38,39^:

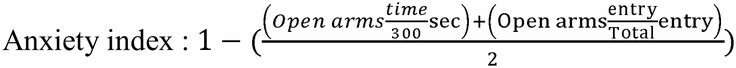

### Open field test

The Open Field test was conducted in a square arena measuring (70L × 70W × 50H cm). At the start of the 10-minute session, each rat was placed in the center of the arena. Locomotor activity and the amount of time spent in the center of the field were recorded for behavioral analysis.

### Sexual interaction test

Sexual interaction was evaluated in two sequential phases: In the first phase, referred to as the *coupling phase*, male preference for the female subject rat was assessed. This was conducted in a three-chambered arena including two identical side chambers (50L × 50W × 50H cm) and a central chamber (20L × 50W × 50H cm). Each side chamber had a transparent cage (15L × 15W × 25H cm) with small perforations allowing limited interaction between the male and female rats. A male rat was placed inside each of the side cages, and the female subject rat was introduced into the central chamber and allowed to explore the entire arena freely for 30 minutes. Female behavior was recorded and analyzed automatically to determine male preference.

In the second phase, sexual behavior was tested in a two-chambered arena consisting of a male chamber (50L × 50W × 50H cm) and a larger “safe” chamber (50L × 70W × 50H cm), connected by three circular doorways (3.5 cm in diameter) that permitted free movement of the female rat but restricted male access. Each trial began with a 20-minute habituation period during which the female remained in the safe chamber. Subsequently, the male preferred in the first phase was introduced into the male chamber, and the female was allowed to explore both chambers freely for 30 minutes. The number of entries into the male chamber (Em), time spent in the male chamber (Tm), as well as the frequency (Gf) and duration (Gd) of genital sniffing and frequency (Mf) and duration (Md) of mounting behaviors were recorded for analysis. These six behavioral parameters were combined into a single, easy-to-understand sexual desire score. This score was created using a z-score transformation based on a pooled control dataset. The score was calculated as described by Guilloux *et al* ^40^ with a slight modification. briefly, Z-score for each parameter measured in the sexual interaction test was calculated as 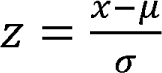 X represents the individual data for each recorded parameter. μ and σ represents the mean and standard deviation of the Control group, respectively. The control group used for this calculation consisted of control data pooled from independent but methodologically comparable studies conducted in our laboratory(n=33). Next, sexual desire score was calculated as

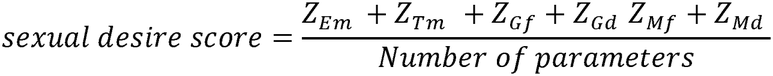

This composite sexual desire score offers an operational measure of female sexual approach and interaction in this paradigm, as it combines entries and time in the male chamber with genital sniffing and mounting behaviors. It should therefore be interpreted as a quantitative measure of sexual motivation based on approach and mounting, rather than a direct assessment of subjective sexual desire. All pain and behavioral assessments were performed by an observer blinded to the experimental conditions.

### Gene-expression analysis

Real-Time PCR was used to evaluate changes at the mRNA level. Briefly, At the end of the experiment rats were sacrificed (n=4 from each group), vulvar and spinal cord were separated, and mRNA was isolated, and converted to complementary DNA (cDNA). Real-Time PCR was performed, and the relative expression of Interleukin-6 (IL-6), Tumor Necrosis Factor Alpha (TNFα), Interleukin-10 (IL-10), ionized calcium-binding adapter molecule 1 (Iba1) Transient Receptor Potential Ankyrin1 (TRPA1), Transient Receptor Potential Vanilloid1 (TRPV1), Metabotropic Glutamate Receptor 5 (mGluR5), Neurokinin 1 Receptor (NK1R) and Cellular Oncogene Fos (C-Fos) were normalized to β-actin (Primers are listed in table 1)and calculated using the ΔΔCt method as previously demonstrated. ^41^

**Table 1.**
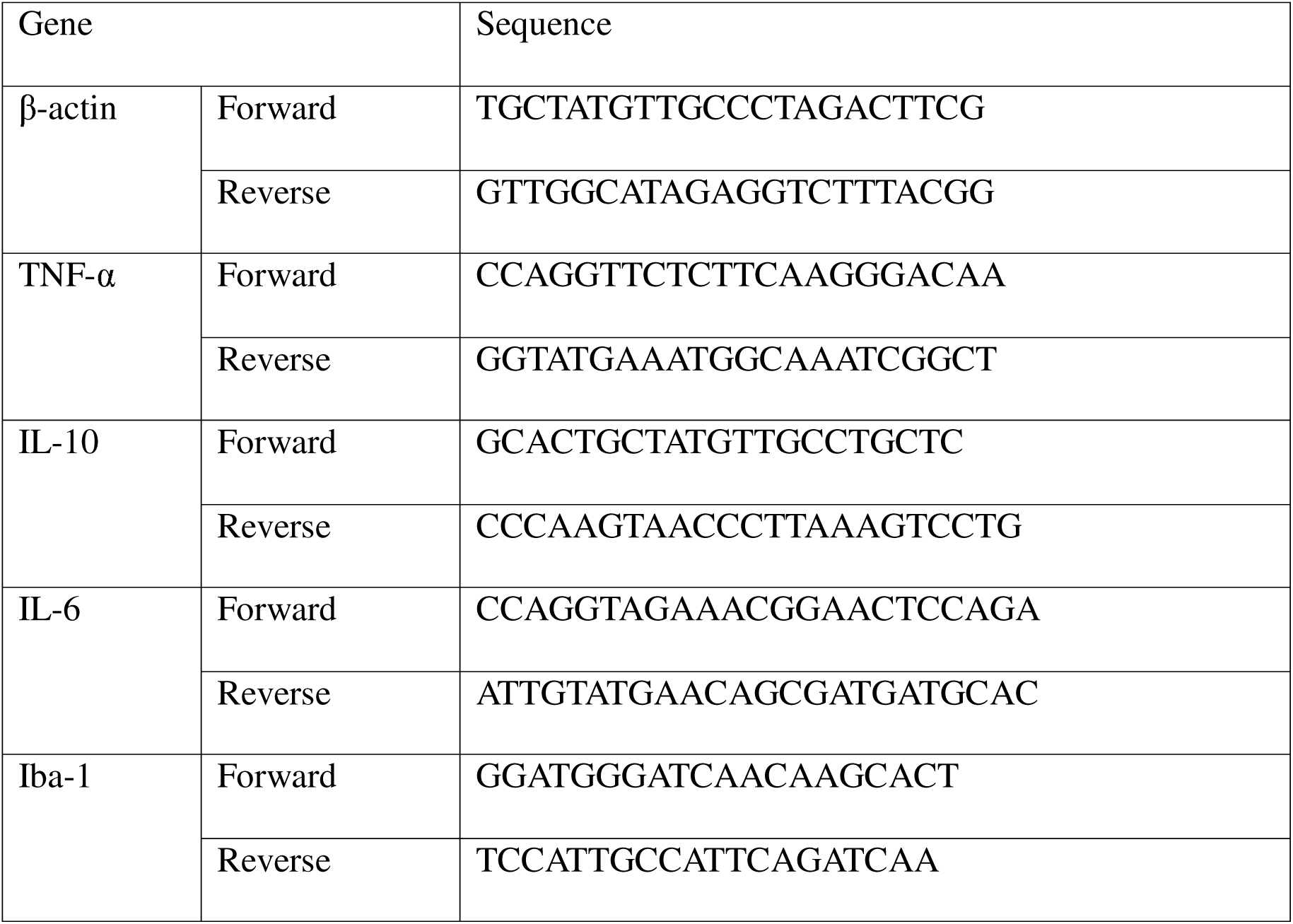
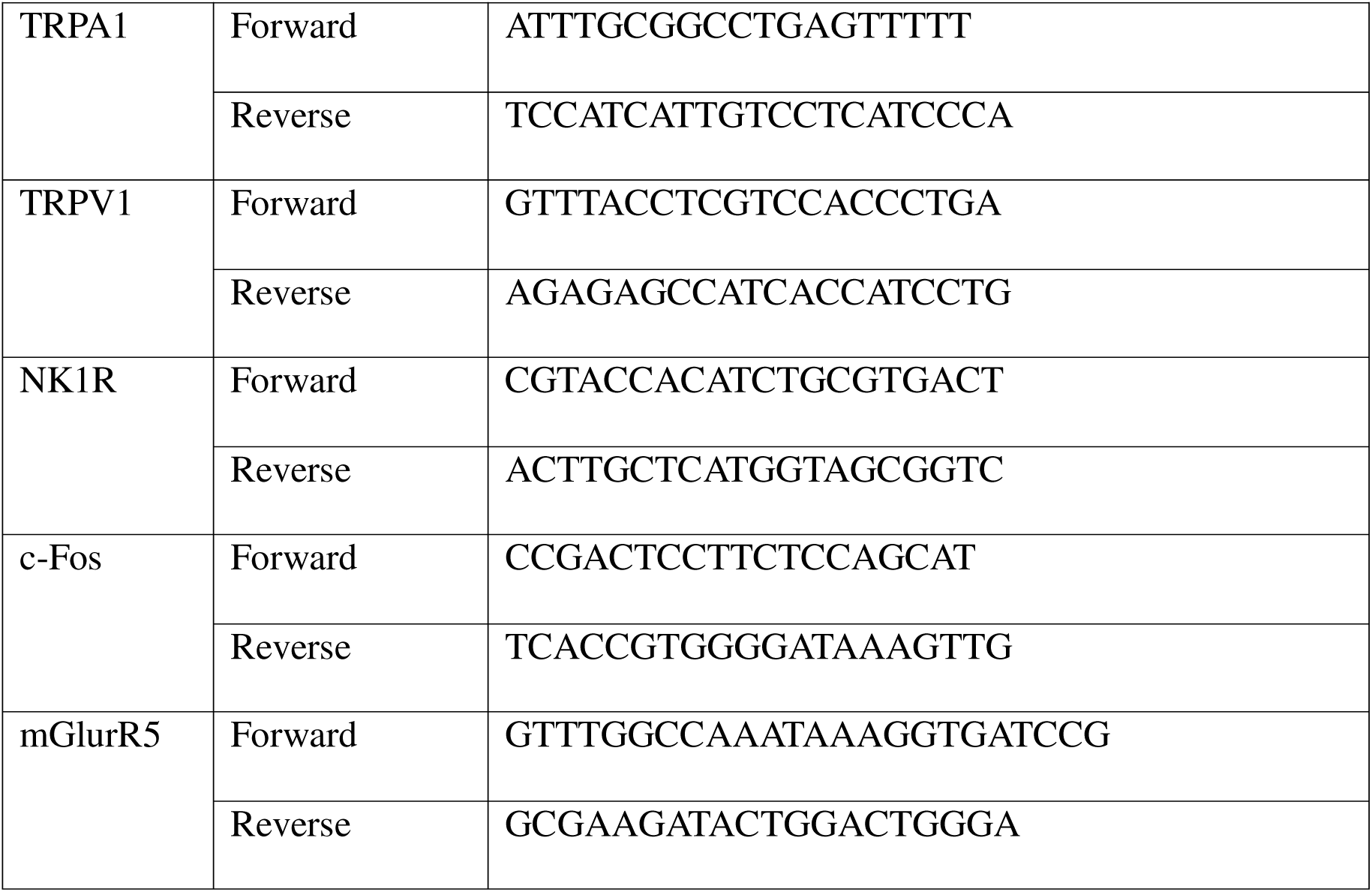
Primer sequences used for quantitative real-time PCR analysis.

### Histology and immunohistochemistry

*Tissue collection:* At the end of the experiment rats were sacrificed (n=4 from each group), the tissues were excised and fixed in 5% paraformaldehyde in phosphate buffer for 1h, followed by paraffin embedding. Sections (5 μm thick) were cut using a microtome and mounted onto Matsunami adhesive glass slides (TM-1190 TOMO, Matsunami).

### Immunofluorescence

Sections were deparaffinized and subjected to heat-induced epitope retrieval. Non-specific binding was blocked using Background Buster (Cat. No. NB306-50, Innovex), followed by three washes in wash buffer. Sections were then incubated with the appropriate primary antibody for 1.5h at room temperature. After washing, slides were incubated with the corresponding secondary antibody for 1.5h at room temperature (Antibodies listed in table 2). Finally, sections were mounted with Fluoromount-G containing DAPI (eBioscience) and allowed to set for 30s.

**Table 2.** Antibodies used for immunofluorescence staining.

| Antibody | Supplier |
|---|---|
| TRPV1 | Rabbit Anti-rat TRPV1 channel (1:500, cat. ACC-029, Alomone labs, Jerusalem) |
| Donkey anti-rabbit | Donkey anti- rabbit IgG dylight® 594<br>(1:500, A20-216D4, Bethyl Laboratories, Inc.), |
| PGP9.5 | Mouse anti-rat protein gene product 9.5 (1:500, Cat No. 66230-1-Ig, Proteintech) |
| Goat anti- mouse | Goat anti- mouse IgG dylight® 488 (1:500, cat. A90-516D2, Bethyl Laboratories, Inc.) |

### Microscopy

Microscopic observations were performed using an Eclipse Ci microscope (Nikon Corp.). For each section, at least two fields were captured using a Nikon DS-Qi2 camera (Nikon Corp.) under identical microscope settings and exposure times. Image analysis was conducted using NIS-Elements analysis software. The density of TRPV1 channels co-localized with PGP 9.5 was quantified by measuring fluorescent pixel intensity. All image analyses were performed by an investigator blinded to the experimental conditions.

### Data analysis

Animals were randomly assigned to experimental groups to minimize potential bias. Sample sizes were chosen based on our previous studies^38,39,42^. Statistical analyses were performed using GraphPad Prism. Data are presented as mean ± SEM. Differences between groups were analyzed using one-way ANOVA, while changes in vulvar mechanical thresholds over time were analyzed using a mixed-model repeated-measures ANOVA with Group (Saline, Zymosan, Zymosan/HBOT) as a between-subjects factor and Time (testing timepoints) as a within-subjects factor. Significant main effects and interactions were followed by Tukey’s post hoc tests. The accepted significance value for all tests was set at P < 0.05.

## Results

### HBOT during vulvar inflammation challenges prevents the development of chronic vulvar hypersensitivity

To investigate whether HBOT during inflammatory insults modulates the development of chronic vulvar pain, rats were injected 3 times with zymosan or saline with 7 days interval between each injection, the Zymosan/HBOT group received daily HBOT from day 1 to day 21 (Fig. 1a). No significant difference in vulvar mechanical threshold was found between the groups at the baseline (F _(2, 21)_ = 0.127, *P*=0.88, Fig. 1b). Following injection of zymosan or saline a significant main effects of Time and Group, as well as a interaction was observed [Time: F _(9, 189)_ = 19.29, *P*<0.001; Group: F _(2, 21)_ = 42.71, *P*<0.001; Time X Group: F _(18, 189)_ = 4.64, *P*<0.001, Fig. 1b]. Post hoc tests showed that zymosan treated rats had significantly lower mechanical thresholds than saline at multiple time points, whereas thresholds in the zymosan/HBOT group were intermediate, thus higher mechanical threshold was observed in the zymosan/HBOT compared to the zymosan group at multiple time points (Fig. 1b). Following repeated vulvar injections, both zymosan groups developed a persistent reduction in vulvar mechanical thresholds compared to saline at 21 and 50 days after the last inflammatory challenge (Fig. 1c&e). Specifically, at both time points, mechanical thresholds in the zymosan and zymosan/HBOT groups remained significantly lower than in saline animals, indicating ongoing hypersensitivity despite the improvement in the zymosan/HBOT group. Yet at days 21 and 50, 100% of the zymosan rats exhibited a ≥33% reduction in mechanical sensitivity threshold relative to baseline. In contrast, only 37% and 50% of the zymosan/HBOT rats showed such a reduction at days 21 and 50, respectively. (Fig. 1c&e). This 33% cut-off, commonly used to define responders in preclinical pain studies, was chosen to capture a robust, clinically meaningful degree of hypersensitivity.

**Fig. 1.**
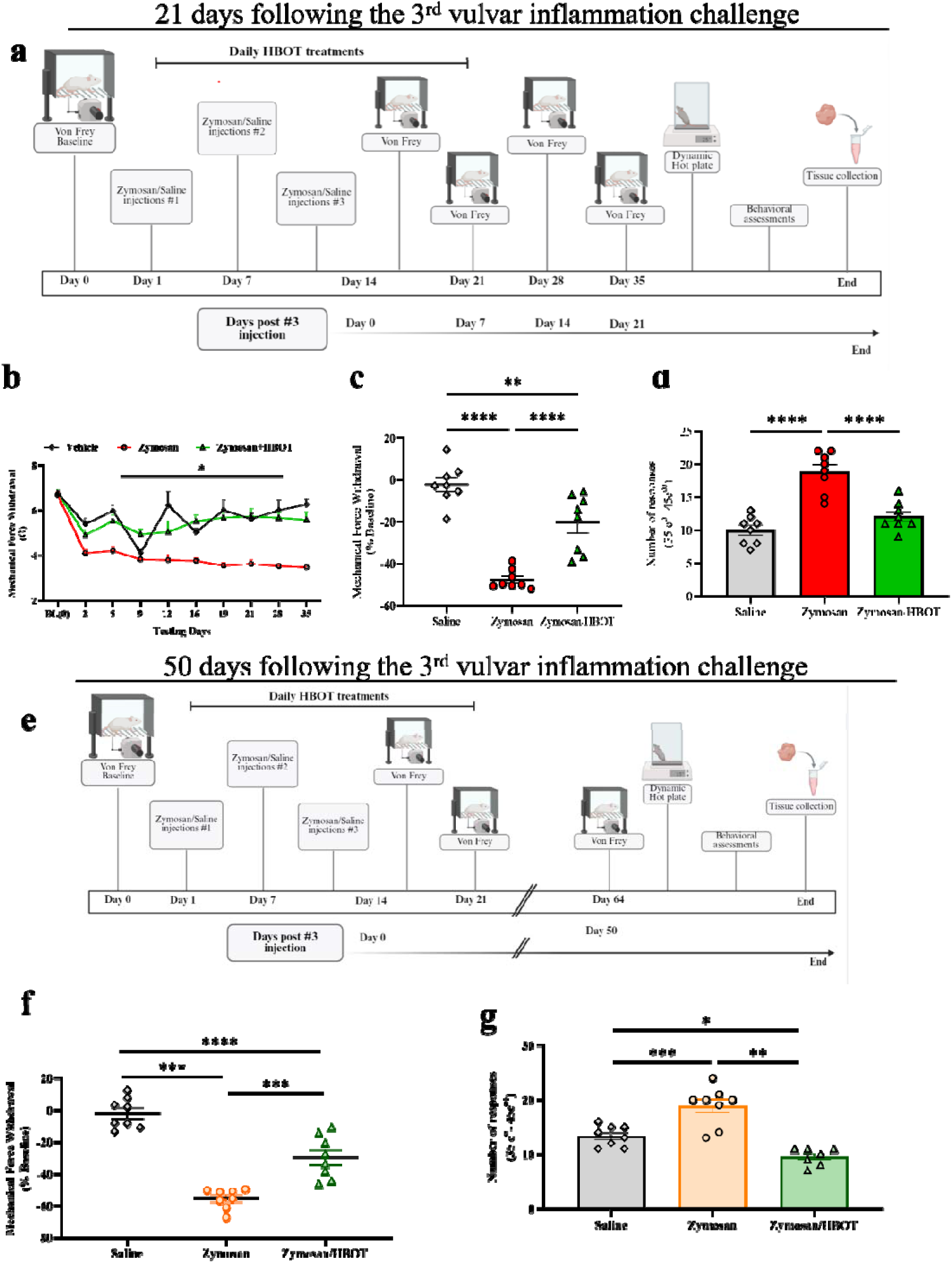
Early treatment with HBOT modulates the development of vulvar hypersensitivity induced by repeated inflammation. (a)Experimental timeline for the 21 days timepoint. Rats received three injections of saline or zymosan 7 days between each injection. HBOT was performed twice daily from the first injection and up to 7 days after the last injection. Mechanical sensitivity was assessed 2 and 5 days following each injection, and every week following the last saline/zymosan injection and up to 21 days following the last zymosan injection. Next thermal and behavioral tests were conducted. At the end of the experiment, animals were sacrificed and tissues were collected. (b) 21 Days Vulvar mechanical sensitivity expressed as g-force. (c) Vulvar mechanical sensitivity expressed as percent change from baseline , 21 Days after the last zymosan injection. (d) Thermal sensitivity expressed as the number of responses between 35–45 °C, 21 days after the last inflammatory challenge. (e) Experimental timeline for the 50 days timepoint. Rats received three injections of saline or zymosan 7 days between each injection. HBOT was performed twice daily from day 1 to day 21. Rats received three injections of saline or zymosan 7 days between each injection. HBOT was performed twice daily from the first injection and up to 7 days after the last injection. Mechanical sensitivity was assessed 2 and 5 days following each injection, and every week following the last saline/zymosan injection and up to 50 days following the last zymosan injection. Next thermal and behavioral tests were conducted. At the end of the experiment, animals were sacrificed and tissues were collected. (f) Vulvar mechanical sensitivity expressed as percent change from baseline , 50 Days after the last zymosan injection. (g) Thermal sensitivity expressed as the number of responses between 35–45 °C, 50 days after the last inflammatory challenge. Data are presented as mean ± SEM (n = 8/group). Repeated measurements of vulvar mechanical withdrawal thresholds over time were analyzed using a mixed-model repeated-measures ANOVA, with Group as the between-subjects factor and Time as the within-subjects factor, followed by Tukey’s multiple comparisons test.*P < 0.05, **P < 0.005, ***P < 0.001.

In contrast, thermal hypersensitivity was completely blocked by HBOT. Thus, the zymosan group showed a robust increase in the number of responses between 35-45 °C compared to both saline and zymosan/HBOT groups at 21 [F _(2, 21)_ = 27.8, *P*<0.001, Fig. 1d] and 50 days [F_(2,20)_ = 24.55, *P*<0.001, Fig. 1f], whereas zymosan/HBOT animals did not differ significantly from saline group (Fig. 1d&f). Together, these findings suggest that HBOT during the early inflammatory phase limits the initiation of nociceptive sensitization, thereby reducing the transition to persistent pain and attenuating long-term vulvar hypersensitivity, potentially through its anti-inflammatory properties.

### Early HBOT limits long-term anxiety-like and reduced sexual motivation behaviors associated with chronic vulvar pain

Locomotion and anxiety-like behavior were evaluated after 21 and 50 days of the 3^rd^ inflammation challenge (Fig. 1a). Notably, there were no differences between groups in total distance traveled in the open field or total arms entries in the EPM at either time point. This indicates that locomotor activity was preserved, and that the group differences primarily reflected anxiety-like or risk-avoidant behaviors rather than motor impairments. Yet at the two time points, we found a significant increase in anxiety-like behavior in the zymosan group compared to the saline group. Specifically, following 21 days of the 3^rd^ inflammation challenge, we observed no differences in entries or time spent in the center of the open field between groups [F_(2,21)_ = 1.635, *P*>0.05, Fig. 2a] & [F_(2,21)_ = 1.425, *P*>0.05, Fig. 2b] respectively. Yet, a significant reduction was observed in the entries and the time spent in the open arms of the elevated plus maze in the zymosan group compared to the saline group [F _(2, 21)_ = 4.99, *P*<0.05, Fig. 2c; F _(2, 21)_ = 4.765, *P*<0.05, Fig. 2d, respectively]. No difference was observed between the zymosan/HBOT group compared to the saline and zymosan group [F _(2, 21)_ = 4.99, *P*=0.3488, Fig. 2c; F _(2, 21)_ = 4.765, *P*=0.1417, Fig. 2d, respectively]. In addition, a higher anxiety index was observed in the zymosan group compared to the saline group [F_(2, 21)_ = 5.39, P < 0.05, Fig. 2e], with no significant difference between the zymosan/HBOT and saline group [F_(2, 21)_ = 5.39, P =0.266, Fig. 2e] However, 50 days after the 3^rd^ inflammatory challenge, zymosan group spent significantly less time in the center of the open field compared to the saline group Fig. 3a). However, the number of center entries exhibited only a non-significant trend toward reduction [Time in center: F _(2, 20)_ = 4.43, *P*<0.05, Fig. 3a; Center entries: F _(2, 20)_ = 3.36, *P=*0.052, Fig. 3b]. In addition, no differences were observed between the zymosan/HBOT group compared to the saline and zymosan group [Time in center: F _(2, 21)_ = 4.43, *P*=0.9593, Fig. 3a; Center entries F _(2, 21)_ = 3.36, *P*=0.9598 Fig. 2d, respectively]. Moreover, a significant reduction was observed in the entries and the time spent in the open arms of the elevated plus maze in the zymosan group compared to the saline group [F _(2, 20)_ = 10.95, *P*<0.05, Fig. 3c; F _(2, 20)_ = 16.65, *P*<0.05, Fig. 3d, respectively]. Notably, the zymosan/HBOT group spent less time in the open arms than the saline group, but not the zymosan group (Fig. 3c&d). In addition, higher anxiety index was observed in the zymosan group compared to the saline and zymosan/HBOT group [F _(2, 21)_ = 10.24, *P*<0.05, Fig. 3e], with no significant difference between the zymosan/HBOT and the saline group [F _(2, 21)_ = 10.24, *P*=0.711, Fig. 3e]. Together, these results indicate that animals with chronic vulvar pain exhibit increased anxiety-like behavior.

**Fig. 2.**
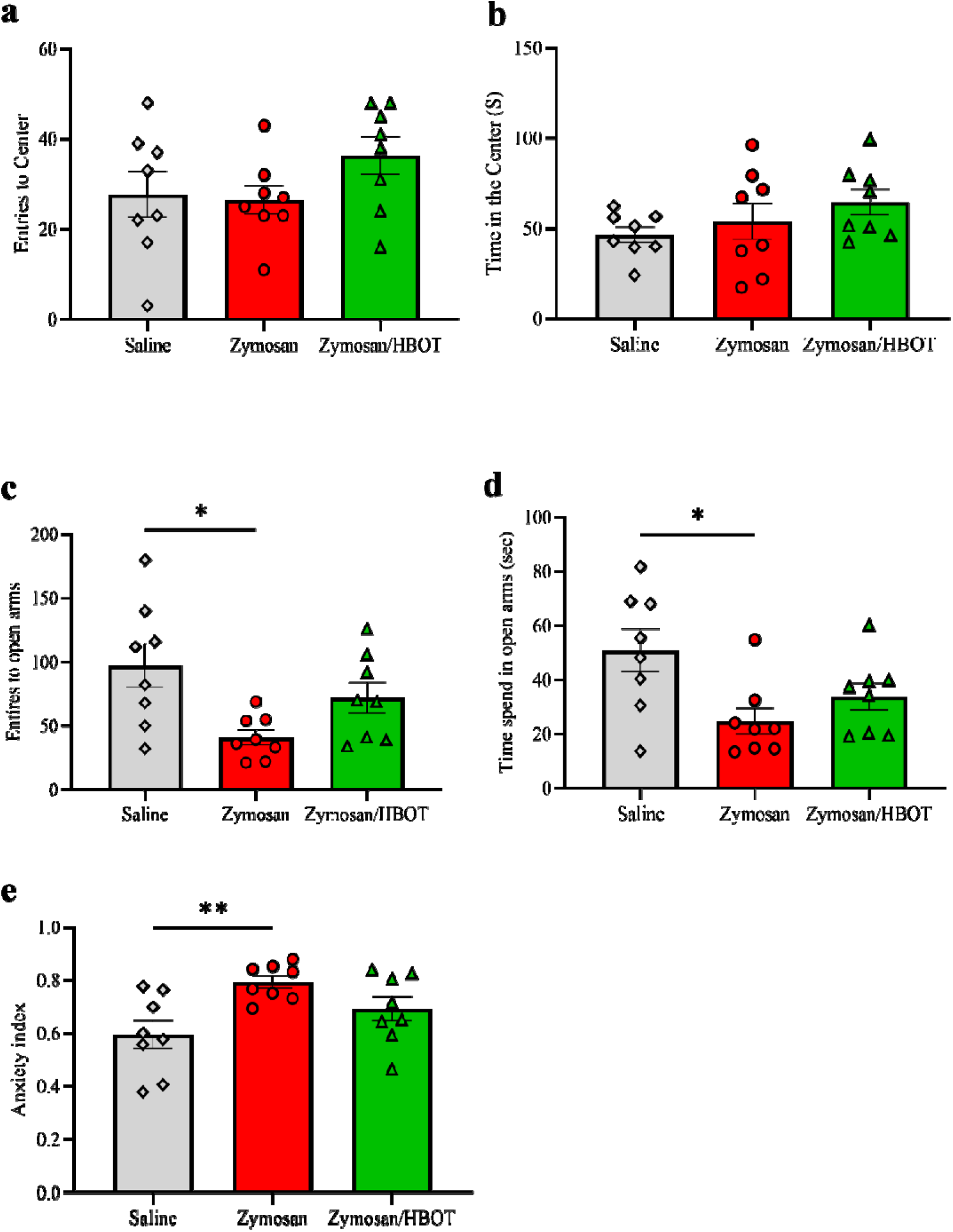
HBOT treatment protected against the development of anxiety-like behavior induced by repeated inflammation, 21 days following the last inflammatory challenge. (a, b) Open field test assessing exploratory activity: (a) number of entries into the center of the arena and (b) time spent in the center(s). (c, d) Elevated plus maze (EPM) test: (c) number of entries into the open arms and (d time spent in the open arms (s). (e) Anxiety index calculated from the EPM test, where higher values (closer to 1) indicate greater anxiety. Data are presented as mean ± SEM (n = 8 per group). *P < 0.05, **P < 0.005, ***P < 0.001.

**Fig. 3:**
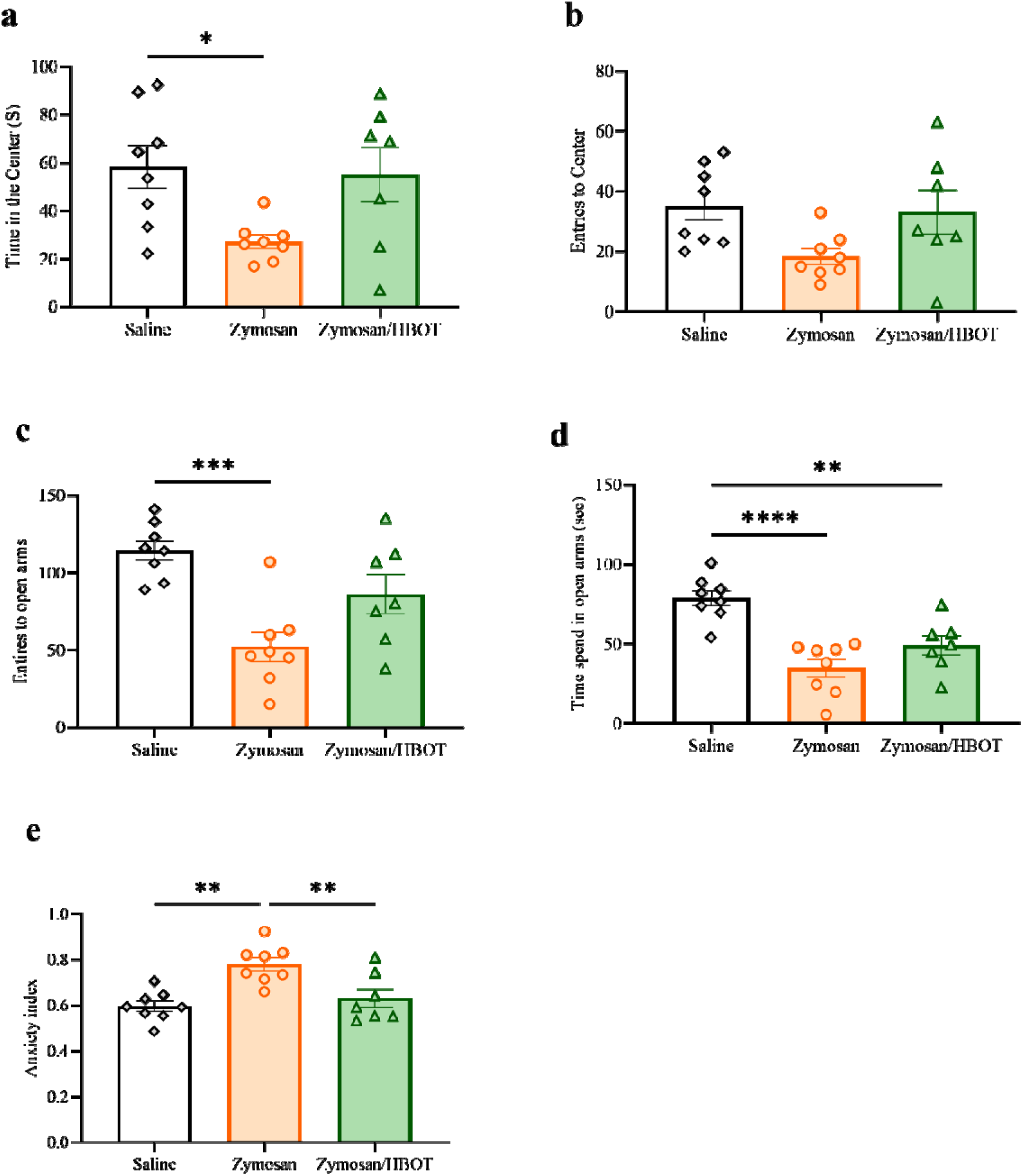
HBOT treatment exerted a protective effect against the development of anxiety-like behavior induced by repeated inflammation, 50 days following the last inflammatory challenged. (a, b) Open field test assessing exploratory activity: (a) number of entries into the center of the arena and (b) time spent in the center(s). (c, d) Elevated plus maze (EPM) test: (c) number of entries into the open arms and (d) time spent in the open arms (s). (E) Anxiety index calculated from the EPM test, where higher values (closer to 1) indicate greater anxiety. Data are presented as mean ± SEM (n = 8 per group). *P < 0.05, **P < 0.005, ***P < 0.001.

Sexual motivation and behaviors were evaluated at 21 and 50 days after the 3^rd^ inflammation challenge (Fig. 1a). At both time points, we observed reduced sexual motivation in the zymosan group compared to the saline and zymosan/HBOT groups. Specifically, following 21 days of the 3^rd^ inflammation challenge, we observed no differences in the number and duration of genital sniffing and in mount duration between the groups (Fig. 4a-d). However, increased mounting frequency was observed in the zymosan/HBOT group compared to the zymosan group [F _(2, 21)_ = 3.78, *P*<0.05, Fig. 4c]. In addition, a lower sexual desire index was observed in the zymosan group compared to the saline group [F _(2, 21)_ = 5.30, *P*<0.05, Fig. 4e], with no significant difference in the zymosan/HBOT compared to the saline, and zymosan groups [F _(2, 21)_ = 5.30, *P*=0.7536, Fig. 4e]. Indicating a partial normalization of sexual interaction.

**Fig. 4.**
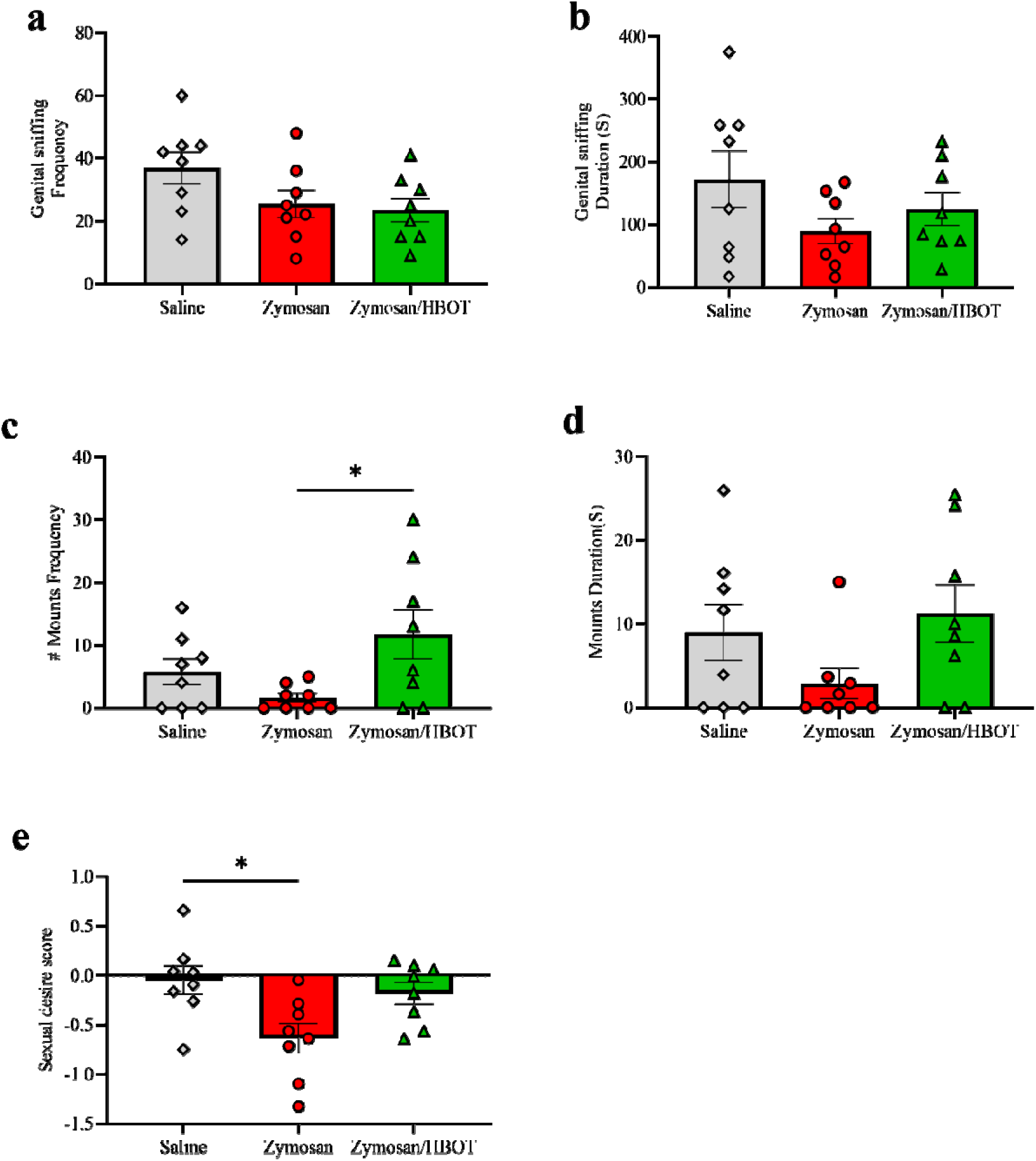
HBOT administered during the early inflammatory stage prevented the impairment of sexual motivation induced by repeated inflammation,21 days following the last inflammatory challenge. (a) Genital sniffing frequency. (c) Total duration of genital sniffing (s). (c) Number of successful mounts by the female subject rat. (d) Total duration of successful mounts by the female subject rat. (e) Sexual desire score, where positive values indicate enhanced sexual motivation and negative values indicate reduced sexual desire. Data are presented as mean ± SEM (n = 8 per group). *P < 0.05, **P < 0.005, ***P < 0.001.

Fifty days after the 3^rd^ inflammation challenge, we observed a significant increase in the number of mounts and duration in the zymosan/HBOT compared to the Zymosan group [F _(2, 21)_ = 5.04, *P*<0.05, Fig. 5c; F _(2, 21)_ = 5.07, *P<*0.05, Fig. 5d, respectively]. With no differences between the zymosan/HBOT and saline group (Fig. 5c&d). In addition, the composite sexual desire was significantly higher in Zymosan/HBOT than in Zymosan [F _(2, 21)_ = 4.01, *P*<0.05, Fig. 5e], but not compared to the saline group. (Fig. 5e). Together, these results indicate that repeated vulvar inflammation induces persistent anxiety-like behavior and reduced sexual motivation. Importantly, HBOT administered during the early inflammatory phase prevents these long-term behavioral alterations. This protective effect is consistent with an early anti-inflammatory action of HBOT, which likely limits the development of central sensitization and neuroinflammatory changes that underlie both affective and motivational components of chronic pain.

**Fig. 5:**
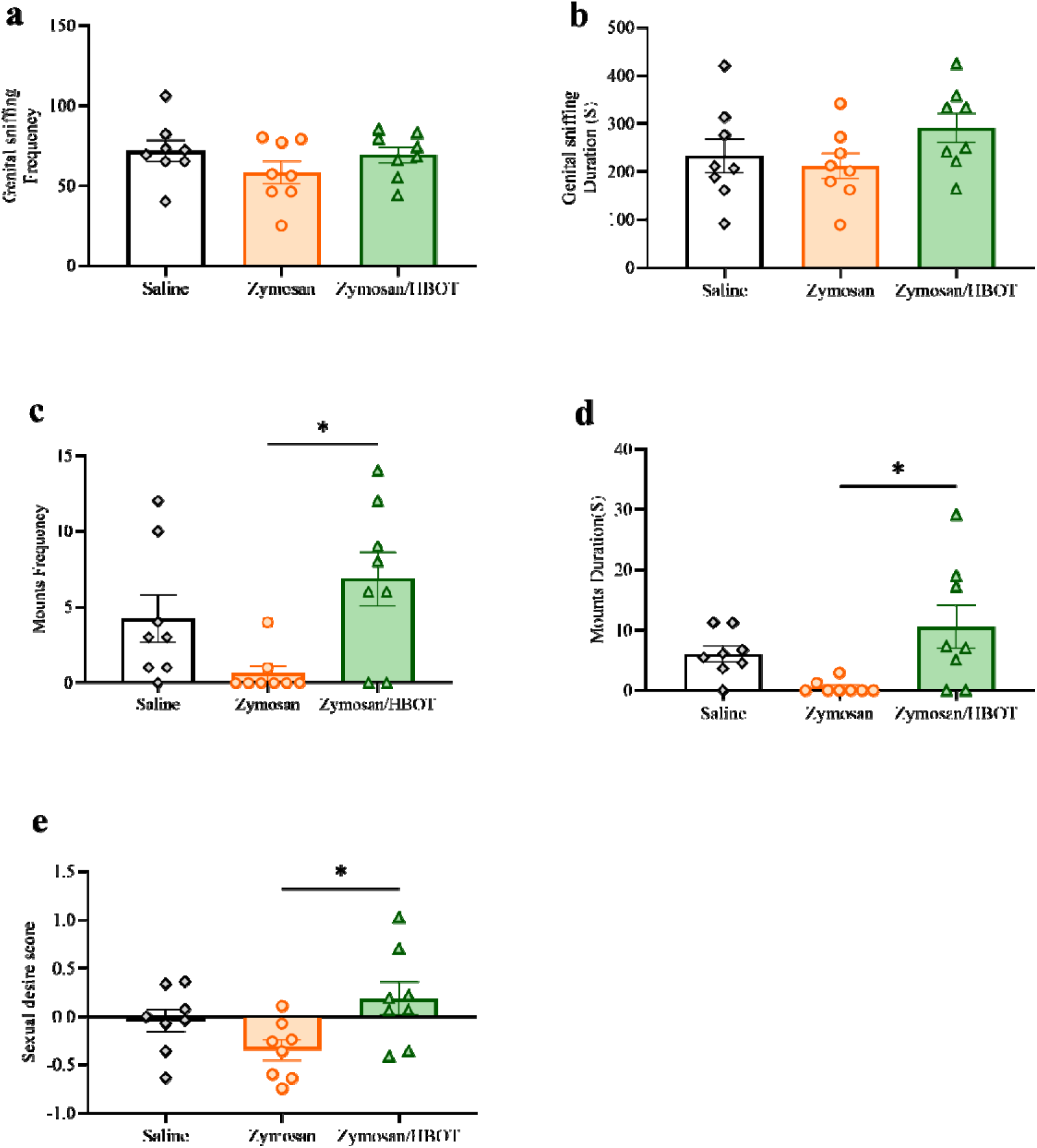
Early HBOT treatment prevents sexual withdrawal caused by repeated inflammation, 50 days following the last inflammatory challenged. (a) Genital sniffing frequency. (b) Total duration of genital sniffing (s). (c) Number of successful mounts by the female subject rat. (d) Total duration of successful mounts by the female subject rat. (e) Sexual desire score, where positive values indicate enhanced sexual motivation and negative values indicate reduced sexual desire. Data are presented as mean ± SEM (n = 8 per group). *P < 0.05, **P < 0.005, ***P < 0.001.

### HBOT dampens early spinal cytokine and microglial marker expression and modifies subsequent neuromodulatory gene-expression during the inflammatory phase

At 21 days after the last inflammatory challenge, zymosan groups showed a significant increase in spinal neuroinflammatory response compared to the saline group [IL-6: F _(2, 9)_ = 6.524, *P* = 0.0197; TNF-a: F _(2, 9)_ = 6.758, *P* = 0.0299; IL-10: F _(2, 9)_ = 8.728, *P* = 0.016; IBA-1: F _(2, 9)_ = 18.68, *P* = 0.0005, Fig. 6a]. In addition, we observed a significant increase in the expression of pain channel-TRPA1 and Substance P receptor neurokinin-1 receptor (NK1R) [TRPA1: F _(2, 9)_ = 4.383, *P* = 0.0469; TRPV1: F _(2, 9)_ = 0.952, *P* = 0.4311; NK1R: F _(2, 9)_ = 7.142, *P* = 0.0133, Fig. 6b], the neuronal activity marker c-Fos and the glutamatergic receptor-mGluR5 [mGluR5: F _(2, 9)_ = 21.71, *P* = 0.0004; c-Fos: F _(2, 9)_ = 4.593, *P* = 0.0363, Fig. 6c] in the zymosan group compared to the saline group. However, early HBOT markedly attenuated the elevation of cytokines and the microglial marker Iba1 (Fig. 6a). More importantly, lower expression levels of inflammatory markers [TNF-a: F _(2, 9)_ = 6.758, *P* = 0.0248; IL-10: F _(2, 9)_ = 8.728, *P* = 0.0123; IBA-1: F _(2, 9)_ = 18.68, *P* = 0.0088, Fig. 6a], and mGluR5 expression [F(2, 9) = 21.71, P = 0.0019, Fig. 6c] were observed in the zymosan/HBOT compared to the zymosan group. Moreover, lower expressions of TRPA1, TRPV1, and c-Fos were observed in the zymosan/HBOT compared to the zymosan group (Fig. 6b&c). Together, these findings indicate that HBOT applied during the early inflammatory phase dampens spinal neuroinflammation and associated neuromodulatory signaling, thereby limiting the establishment of central sensitization processes that underlies persistent pain and the associated behavioral alterations.

**Fig. 6.**
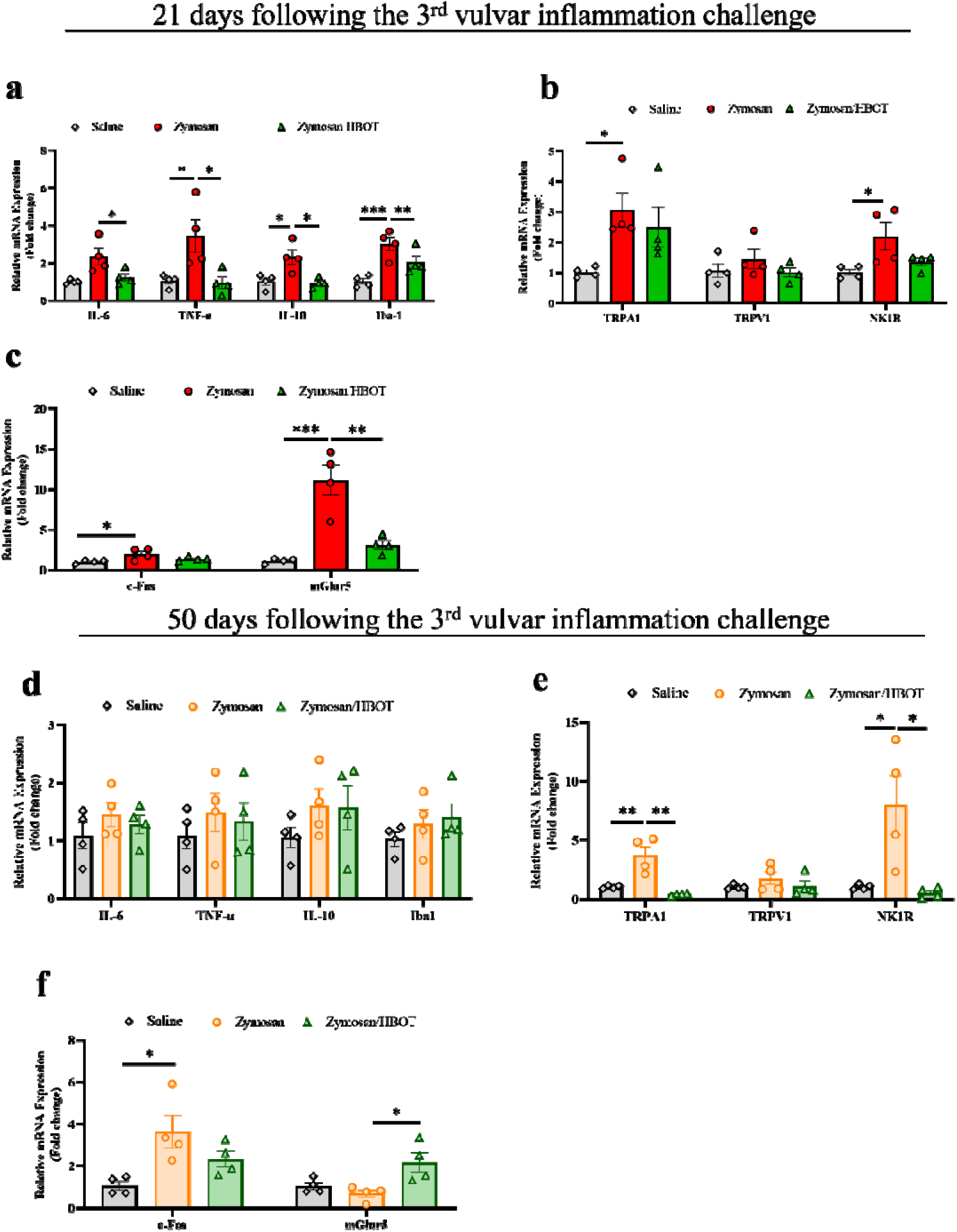
HBOT reduces inflammation and prevents neuromodulation of pain signaling components in the spinal cord, 21 and 50 days following the last inflammatory challenge. (a-d) represents the relative mRNA expression in the spinal cord 21 days following the last inflammatory challenge. (a) Relative expression of inflammatory markers IL-6, TNF-α, IL-10, and IBA1. (b) Relative expression of TRPA1, TRPV1 and Neurokenine1 receptor (c) Relative expression of the c-Fos and mGlure5. (d-f) represents the relative mRNA expression in the spinal cord 50 days following the last inflammatory challenge. (d) Relative expression of inflammatory markers IL-6, TNF-α, IL-10, and IBA1. (e) Relative expression of TRPA1, TRPV1 and Neurokenine1 receptor (f) Relative expression of the c-Fos and mGlure5. Data are presented as mean ± SEM (n = 4 / group). One-way ANOVA followed by Tukey’s multiple comparisons test. *P < 0.05, **P < 0.005, ***P < 0.001.

### HBOT prevents long-term neuromodulatory and neuroplasticity gene-expression changes after the inflammatory phase

By 50 days after the 3^rd^ vulvar inflammation, spinal expression of IL-6, TNF-α, IL-10, and Iba1 were not different between groups (Fig. 6d). In contrast, several neuromodulatory markers remained highly expressed in the zymosan group compared to the saline group including TRPA1, NK1R and c-Fos [TRPA1: F _(2, 9)_ = 16.62, *P* = 0.0043; TRPV1: F _(2, 9)_ = 0.99, *P* = 0.406; NK1R: F _(2, 9)_ = 6.143, *P* = 0.0411, c-FOS: F _(2, 9)_ = 6.066, *P* = 0.0171, Fig. 6e&f]. Notably, the zymosan/HBOT group shows a lower expression of some genes compared to the zymosan [TRPA1: F _(2, 9)_ = 16.62, *P* = 0.0011; NK1R: F _(2, 9)_ = 6.143, *P* = 0.029, Fig. 6e&f], and tended on average to show a lower expression of TRPV1, and c-FOS compared to the zymosan group (Fig. 6d&e). While higher expression of mGluR5 was observed in the zymosan/HBOT compared to the zymosan group [F _(2, 9)_ = 6.462, *P* = 0.0183, Fig. 6f]. These molecular effects align with the observed long-term behavioral outcomes, including reduced mechanical and thermal hypersensitivity and partial normalization of anxiety-like behavior and sexual motivation. Together, these findings support a model in which early HBOT interrupts the transition from acute inflammation to chronic pain by constraining neuroinflammation-driven neuromodulatory remodeling.

### HBOT reduces vulvar TRPV1 upregulation in sensory nerves long after inflammation

After 50 days of the 3^rd^ inflammation challenge, we examined TRPV1 gene expression and protein levels in the vulva. We found a significant increase in the expression of TRPV1 at the mRNA level [F _(2, 9)_ = 8.38, *P* = 0.008, Fig. 7a] in the zymosan group compared to the saline and zymosan/HBOT group (Fig. 7a). While no significant difference was observed between the saline and zymosan/HBOT group (Fig. 7a). Moreover, we examined the protein expression of TRPV1 channel with the sensory neuronal marker PGP9.5 in the vulvar tissue. We found a significant increase in the expression of TRPV1 co-localized with PGP9.5 [F _(2, 9)_ = 32.02, *P* < 0.05, Fig. 7b&c] in the zymosan and the zymosan/HBOT group compared to the saline. Notably, the zymosan/HBOT group has shown lower expression levels of TRPV1 compared to the zymosan group [F _(2, 9)_ = 32.02, *P* = 0.0055, Fig. 7b&c]. These findings indicate that repeated inflammation induces persistent peripheral sensitization, reflected by increased TRPV1 expression in vulvar sensory neurons. Importantly, HBOT administered during the early inflammatory phase attenuates this long-term upregulation, consistent with its early anti-inflammatory action. By limiting the initial inflammatory response, HBOT likely reduces downstream nociceptor sensitization and peripheral neuroplasticity, which aligns with the observed long-term reductions in pain-related behaviors and central neuromodulatory changes.

**Fig. 7.**
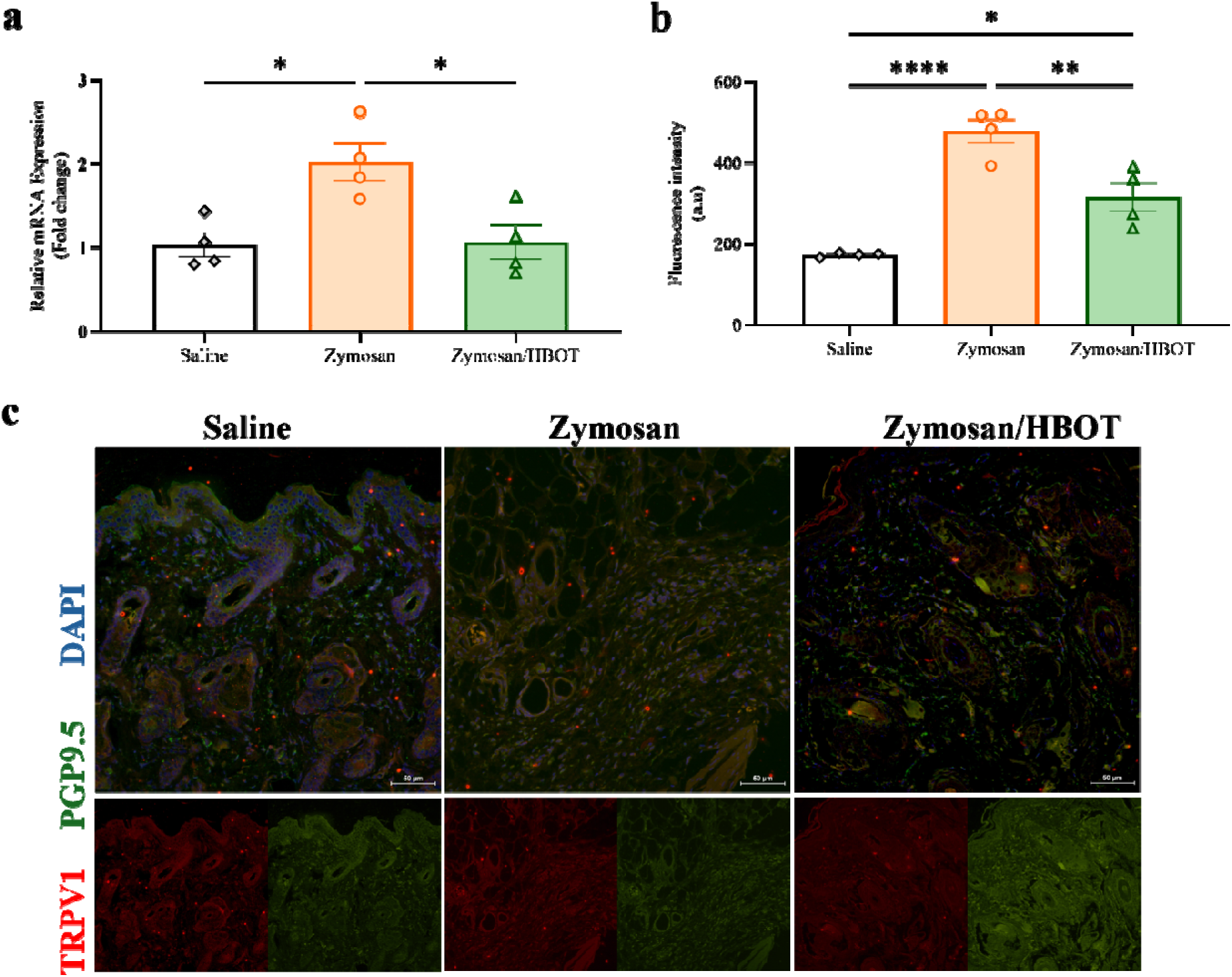
Early HBOT prevents the upregulation of the TRPV1 channels in the vulvar area. (a) Relative mRNA expression of TRPV1 in the vulvar area. (b) Fluorescence intensity (arbitrary units) showing colocalization of TRPV1 and PGP-9.5 in the vulvar area. (c) Representative images of TRPV1 and PGP-9.5 expression in vulvar neurons.). Data are presented as mean ± SEM (n = 4 / group). One-way ANOVA followed by Tukey’s multiple comparisons test. *P < 0.05, **P < 0.005, ***P < 0.001.

## Discussion

The current study highlights the important roles of neuroinflammation and neuromodulation in the development and maintenance of chronic vulvar pain induced by recurrent vulvar inflammation. Here, we found that repeated vulvar inflammation led to long-term persistent mechanical and thermal vulvar hypersensitivity, heightened anxiety-like behaviors, and reduced sexual motivation, without impacting locomotor activity. More critically, early administration of HBOT during the vulvar inflammatory phase limited the development of vulvar pain symptoms and anxiety-like behavior, and mitigating the decline in sexual-associated behavioral. These effects were associated with reduced neuroinflammation and attenuated neuromodulatory changes along the vulvar-spinal sensory pathway. These findings support a beneficial role for HBOT in regulating peripheral inflammation and spinal neuroinflammation during the inflammatory phase, potentially limiting the progression from acute to chronic vulvar pain.

Our findings support a two-stage model of pain development in this case of vulvar inflammation: Initially, repeated vulvar Zymosan injections trigger a neuroimmune-dominated phase, characterized by increased spinal cytokine levels, microglial activation, and alterations in nociceptive signaling^43,44^. Later, spinal inflammatory markers mostly return to normal, but neuromodulatory changes in spinal and vulvar pain pathways persists. These ongoing changes are linked to continued vulvar hypersensitivity, anxiety-like behaviors, and reduced sexual motivation ^45^. Targeting the early neuroimmune phase with HBOT attenuates the initial response and reduces subsequent plasticity, underscoring the importance of timing in neuroimmune treatments to prevent progression from acute pain to chronic vulvodynia-like conditions^6,46,47^.

Consistent with previous research using this model, repeated vulvar inflammation caused lasting mechanical and thermal hypersensitivity that persisted for at least 50 days after the final event challenge^6^. This ongoing hypersensitivity was associated with increased anxiety-like behavior in both the elevated plus maze and the open field tests, without any movement deficits, indicating heightened risk-avoidant or anxiety-like behavior rather than a general motor impairment. ^48^ In the social and sexual domains, females treated with zymosan showed decreased interaction with the male partner, as reflected by a lower composite sexual desire score, suggesting reduced sexual motivation during the chronic phase.

Importantly, early HBOT did not eliminate chronic hypersensitivity but clearly reduced its severity. Mechanical thresholds in the Zymosan/HBOT group remained lower than those in Saline animals at later time points, yet fewer animals met the predefined ≥33% reduction criteria, and thermal responses were mostly normalized. Similarly, HBOT partially restored sexual interaction: in 21 days, it increased the number of mounts compared to untreated Zymosan animals without fully normalizing the combined sexual desire score. By 50 days, the sexual desire score in the HBOT group approached Saline levels. Hence, early HBOT limits but does not entirely prevent the development of chronic pain-related and affective motivational issues.

At the molecular level, the timeline of molecular changes in the spinal cord strongly supports the two-stage framework. Twenty-one days after the last inflammatory challenge, zymosan-treated rats showed a clear spinal neuroinflammatory response characterized by significant increased expression levels of L-6, TNF-α, and IL-10, as well as increased expression of the microglial marker Iba1. Meanwhile, key nociceptive and neuromodulatory markers, including TRPA1, TRPV1, NK1R, c Fos, and mGluR5, were upregulated. These findings suggest an early phase characterized by the upregulation of glial-derived cytokines alongside enhanced excitatory signaling, collectively contributing to the development of central sensitization within spinal nociceptive circuits^49–52^.

Early HBOT suppressed IL 6, TNF α, IL 10, and Iba1 expression at 21 days and reduced the upregulation of TRPA1, TRPV1, NK1R, mGluR5, and c Fos, supporting the idea that controlling early neuroinflammation lessens subsequent central sensitization^33,53^. Therefore, the primary mechanistic role of HBOT appears to be reducing the severity of the initial neuroimmune response, which in turn influences the subsequent development of pathological nociceptive plasticity.

By 50 days, inflammatory markers normalized across groups, but neuromodulatory markers and behavior still differed. Spinal cytokine and Iba1 expression had largely returned to baseline, indicating resolution of overt neuroinflammation. In contrast, zymosan-treated rats continued to show elevated expression of nociceptive and modulatory genes, including TRPA1, TRPV1, NK1R, c Fos, and mGluR5. suggesting that persistent hypersensitivity is driven by long-term changes in excitatory and modulatory signaling rather than ongoing inflammation. Collectively, these findings support a two-stage model in which an initial neuroinflammatory response triggers the development of central sensitization, followed by a later phase in which persistent pain is maintained by central sensitization rather than ongoing inflammation. Early HBOT intervention attenuates this transition by suppressing the initial neuroimmune response, thereby limiting the establishment of long-term maladaptive nociceptive plasticity rather than exerting sustained anti-inflammatory effects. The peripheral aspect of this model also supports the two-stage neuroimmune plasticity framework. Repeated vulvar inflammation caused long-lasting increases in TRPV1 levels in vulvar tissue at both the mRNA and protein levels, along with increased colocalization of TRPV1 and the sensory neuron marker PGP 9.5. This pattern likely indicates heightened peripheral nociceptor excitability, which contributes to vulvar hypersensitivity^6,14,26,54^. Early HBOT normalized TRPV1 mRNA expression and partially reduced TRPV1/PGP 9.5 immunofluorescence, which remained higher than in saline-treated animals. These findings support the idea that early intervention that modulates peripheral inflammation and nociceptor signaling can limit, but not fully prevent, the development of peripheral sensitization that underlies chronic vulvar pain.

Several limitations should be acknowledged. First, the causal relationships among specific cytokines, microglial activation, neuromodulatory changes, and behavior remain speculative; further research utilizing targeted cytokine blockers, microglial inhibitors, or receptor-specific antagonists will be necessary to establish whether these pathways are both necessary and sufficient. Second, the stage of the estrous cycle was not explicitly controlled, which could affect variability in pain and sexual behavior; this factor should be addressed in future studies. Finally, the HBOT protocol is intensive and designed for this animal model; additional research is needed to determine the minimal effective dose and to compare HBOT with more targeted anti-inflammatory or glial-specific agents.

Despite these limitations, the current findings clearly relate to conditions like provoked vulvodynia. Our data suggest that in clinical situations characterized by recurrent vulvovaginal inflammation, such as repeated candidal infections or vestibulitis, early anti-inflammatory treatments targeting spinal and peripheral neuroimmune responses may lower the risk of developing chronic vulvodynia^11,12^. HBOT here acts as a well-established, multi-effect anti-inflammatory and neuroprotective treatment that, when used during the nociceptive/inflammatory phase, reduces both early neuroimmune activation and subsequent nociceptive plasticity^34,55^. The main idea is that properly timed anti-inflammatory interventions targeting nociceptive pathways, such as HBOT, cytokine inhibitors, or glial modulators, could prevent or lessen the development of chronic pain.

In conclusion, this study supports a neuroimmune model in which early inflammatory events drive long-term hypersensitivity and sustained neuromodulatory changes within central nociceptive pathways. Our findings demonstrate that intervention during recurrent nociceptive insults can significantly influence long-term pain outcomes. Notably, early hyperbaric oxygen therapy (HBOT) emerges as a potential approach strategy that limits the transition from acute inflammation to chronic pain in provoked vulvodynia^44,45^. Future research should investigate alternative and additional methods to modulate early neuroimmune responses, determine precise therapeutic windows, and ultimately assess whether similar early intervention strategies can lessen the burden of chronic vulvar pain in women.

## Acknowledgements

Prof. Putterman., C (Azrieli Faculty of Medicine, Bar-Ilan University, Zefat, Israel) for his support in research logistics; Dr. Bang., S and for her kind help in results interpretation and validation.

## Data Availability Statement

The data that support the findings of this study are available from the corresponding author upon reasonable request.

## List of abbreviations

ANOVA: Analysis of Variance
ATA: Atmospheres Absolute
cDNA: Complementary DNA
C-Fos: Cellular Oncogene Fos
CNS: Central Nervous System
DAPI: 4′,6-Diamidino-2-Phenylindole
DHP: Dynamic Hot Plate
EPM: Elevated Plus Maze
HBOT: Hyperbaric Oxygen Therapy
Iba1: Ionized Calcium-Binding Adapter Molecule 1
IL-1β: Interleukin-1 Beta
IL-6: Interleukin-6
IL-10: Interleukin-10
mGluR5: Metabotropic Glutamate Receptor 5
mRNA: Messenger Ribonucleic Acid
NK1R: Neurokinin 1 Receptor
NMDA: N-Methyl-D-Aspartate
PCR: Polymerase Chain Reaction
PGP9.5: Protein Gene Product 9.5
PV: Provoked Vulvodynia
SEM: Standard Error of the Mean
TNF-α: Tumor Necrosis Factor Alpha
TRPA1: Transient Receptor Potential Ankyrin 1
TRPV1: Transient Receptor Potential Vanilloid 1

